# SPE-13 is a small sperm transmembrane protein required for *Caenorhabditis elegans* gamete fusion

**DOI:** 10.64898/2026.12.23.776569

**Authors:** Yamei Zuo, Saai Suryanarayanan, Katherine A. Maniates, Han Wang, Pavan Kadandale, Indrani Chatterjee, Emily Putiri, Betty Y. Kong, Morgan McGovern, Elena Guskova, Andrew Golden, Harold E. Smith, Tim L. Kroft, Luca Jovine, Amber R. Krauchunas, Andrew W. Singson

## Abstract

Mutations in the *Caenorhabditis elegans spe-13* gene result in sperm-specific loss of fertility. Mutant sperm are indistinguishable from wild-type sperm with regards to their morphology, motility, migratory behavior, and their ability to contact oocytes at the normal site of fertilization in the reproductive tract. Despite contact between sperm and oocyte, sperm from *spe-13* mutants fail to fuse with the oocytes. The *spe-13* gene is predicted to encode a small 130 amino acid single-pass transmembrane protein. Several other small single-pass membrane molecules have been implicated in fertilization in other species as well as in viral fusion pathways. CRISPR/Cas9 mediated fluorescent tagging of SPE-13 shows that the protein localizes to spermatid secretory vesicles (Membranous Organelles – MOs). Upon sperm activation, MOs fuse with the plasma membrane, sperm acquire motility, and SPE-13 redistributes to include the sperm surface. This surface localization places SPE-13 on the cell plasma membrane where other sperm function molecules localize and are hypothesized to form a molecularly complex fertilization synapse during sperm-oocyte contact. This places SPE-13 in a position in wild-type sperm where it could function as part of the fertilization synapse and help mediate gamete fusion.

**Highlights:**

- In *C. elegans, spe-13* is specifically required for the process of fertilization.
- SPE-13 localizes to the plasma membrane of spermatozoa.
- *spe-13* encodes a 130 amino acid protein with a single transmembrane domain and is reminiscent of viral fusion associated small transmembrane (FAST) molecules.
- We propose SPE-13 is part of the fertilization synapse.

## 1. Introduction

The study of mutations affecting sperm-egg interactions provides valuable insights into the molecular mechanisms of fertilization (Deneke and Pauli, 2021; Lu and Ikawa, 2022; Mei and Singson, 2021b; Singson, 2001). Advances in forward and reverse genetic approaches have accelerated the discovery of fertility genes across various species (Bianchi and Wright, 2020; Maniates and Singson, 2023; Mei and Singson, 2021b). This growing molecular complexity has led to the concept of the fertilization synapse, where sperm and egg surface molecules interact both in cis and trans to mediate gamete recognition, binding, and fusion (Krauchunas et al., 2016). A comprehensive understanding of fertilization at the molecular level will require a complete knowledge of the sperm and egg components involved in the fertilization synapse and their interactions.

The nematode *C. elegans* has been a key model system for the identification and study of genes required for fertilization (Mei and Singson, 2021a). *C. elegans* primarily exist as hermaphrodites, which produce sperm and eggs sequentially and can self-fertilize. They also exist as males that produce sperm and can mate with hermaphrodites. This androdiecious mode of reproduction has facilitated the isolation and maintenance of mutations affecting sperm development or function (L’Hernault et al., 1988; Singson, 2001). To date, nine *C. elegans* genes (*spe-9, spe-36, spe-38, spe-40, spe-41, spe-42, spe-45, spe-49, spe-51*) have been published that, when mutated, result in the production of morphologically normal and motile sperm that fail to fertilize oocytes despite direct sperm-oocyte contact at the normal site of fertilization in the hermaphrodite spermatheca (Chatterjee et al., 2005; Elango et al., 2026; Krauchunas et al., 2023; Kroft et al., 2005; Mei et al., 2023; Nishimura et al., 2015; Singaravelu et al., 2015; Singson et al., 1998; Wilson et al., 2018; Xu and Sternberg, 2003). Several of these genes likely have deeply conserved fertilization functions between worms and vertebrates, including the immunoglobulin superfamily molecules SPE-45, SPE-51 and SPE-40/FAM187 (Elango et al., 2026; Krauchunas and Singson, 2016; Mei et al., 2023; Nishimura et al., 2015; Singaravelu et al., 2015) and the DC-STAMP proteins SPE-42 (Kroft et al., 2005) and SPE-49 (Wilson et al., 2018).

A temperature-sensitive mutation in the *spe-13* gene (*spe-13(hc137)*) was first reported in 1988 (L’Hernault et al., 1988) and exhibited a mutant phenotype similar to sperm-specific fertilization mutants. The single allele of *spe-13* and its genomic location near a telomere of chromosome I posed significant challenges for molecular analysis. Efforts to molecularly map the gene and perform transgenic rescue with large genomic cosmid and yeast artificial chromosome (YAC) clones from the end of chromosome I were unsuccessful due to instability or internal deletions of these clones, likely caused by sequences near the left telomere of chromosome I (unpublished observations). Early attempts at whole genome sequencing using Sequence by Oligonucleotide Ligation and Detection (SOLiD) technology (McKernan et al., 2009; Smith et al., 2008) were costly and lacked the bioinformatics support needed to identify the *spe-13(hc137)* molecular lesion. Advances in whole genome sequencing have enabled us to now identify the *spe-13* gene.

Here, we present a comprehensive phenotypic analysis of *spe-13*, including our characterization of a CRISPR/Cas9-generated null allele (*spe-13(syb4925)*). Both *spe-13* mutant males and hermaphrodites produce morphologically normal sperm that are incapable of fertilization despite direct contact with oocytes in the reproductive tract. Using whole genome sequencing and transgenic rescue experiments, we identified that *spe-13* encodes a 130 amino acid single-pass transmembrane molecule. CRISPR/Cas9-mediated fluorescent tagging and advanced structured illumination microscopy (SIM) revealed that SPE-13 localizes in membranous organelles (MOs) of round non-motile spermatids. During spermiogenesis, MOs fuse with the plasma membrane and some SPE-13 moves from the MOs to the plasma membrane. This localization pattern mirrors that of SPE-36 (Krauchunas et al., 2023), SPE-38 (Zuo et al., 2023), SPE-40 (Elango et al., 2026), and SPE-51 (Mei et al., 2023), suggesting that SPE-13 is positioned in mature and motile sperm where it can directly interact with other sperm function molecules in cis and oocyte molecules in trans during *C. elegans* fertilization.

## 2. Materials and Methods

### 2.1 Strain maintenance

All the strains were cultured and maintained as previously described (Brenner, 1974). Worms were cultured on MYOB plates and experiments were conducted at 20°C unless otherwise specified. All strains were derived-from N2, except for CB4856 which was used for genetic mapping. The original *spe-13(hc137)* allele was identified through a forward genetic screen described in 1988 (L’Hernault et al., 1988). This strain was initially maintained by crossing with N2 males and selecting for sterile F2 progeny. The *spe-13(xy4)* allele was isolated with a previously reported forward genetic screening strategy (Singaravelu et al., 2015). Following the identification of the *spe-13* gene through whole-genome sequencing, *spe-13* mutant strains were maintained with an extrachromosomal array carrying the wild-type *spe-13* gene.

Strains used in this study: N2, CB4856, DR466: *him-5(e1490)*, BA17: *fem-1(hc17)*, CB224: *dpy-11(e224)*, BA794: *spe-13(hc137)*, BA800: *spe-13(hc137); him-5*, AD300: *spe-13(syb4925); asEx97*, AD353: *spe-13(syb4925); him-5(e1490); asEx97*, XK231: *spe-13(xy4)*, AD312: *spe-13(syb6603 [spe-13::gfp]),* AD318: *spe-13(syb6603* [*spe-13::gfp*])*; him-5(e1490)*.

### 2.2 Brood sizing assays

To assess fertility of the hermaphrodites, individual L4 stage animals were placed on a culture plate with a single small spot of *E. coli* and transferred to a new plate every 24 hours. The total progeny produced over the first five days was recorded as the brood size. For ovulation assays, both progeny and oocytes were counted throughout the reproductive lifespan of the hermaphrodites. For male fertility analysis, three L4 males were placed with one L4 Dpy hermaphrodite on plates with a single small spot of *E. coli* for 24 hours. The Dpy phenotype is recessive. The males were then removed, and the hermaphrodite was transferred to a new plate for an additional 24 hours. Progeny were counted after 48 hours post mating, distinguishing between non-Dpy progeny (WT outcross progeny) and Dpy progeny (self-progeny).

### 2.3 Light microscopy

Animals were mounted in 10 mM levamisole on a thin agarose pad. Differential interference contrast (DIC) images were captured using a Zeiss Universal microscope.

### 2.4 DAPI staining

Hermaphrodites were washed three times in M9 and fixed in cold methanol. Following fixation, they were washed in PBS and mounted on an agarose pad with Vectashield mounting medium containing DAPI for imaging with a Zeiss Universal microscope.

### 2.5 Sperm dissection and activation

Males were plated with hermaphrodites of the same genotype overnight, and the following day the hermaphrodites were dissected in sperm media to release male-derived and hermaphrodite-derived sperm and examine *in vivo* activated sperm morphology or protein localization. Hermaphrodites isolated at the L4 stage were dissected the following day in sperm media to examine *in vivo* activated hermaphrodite-derived sperm morphology. Males were isolated from hermaphrodites overnight and dissected in sperm media the following day to determine protein localization in spermatids or treated with Pronase to test for *in vitro* sperm activation.

### 2.6 Male sperm motility assay

L4 males were plated with *fem-1(hc17)* L4 hermaphrodites at a 3:1 ratio overnight. Hermaphrodites were then DAPI stained and assessed for sperm presence in the spermatheca indicating sperm transfer and sperm motility.

### 2.7 Electron microscopy

Transmission electron microscopy (TEM) of sperm in the spermatheca was performed as previously described (L’Hernault and Roberts, 1995). Animals were anesthetized with 0.5% propylene phenoxyethanol in M9 buffer and fixed in 0.1 M HEPES buffer 2.5% glutaraldehyde for 3∼4 hours. They were then post-fixed in 1% osmium tetroxide for 1 hour before being embedded in a thin layer of 1% agar. A drop of molten 1% agar was used to cover the animals and cut out the agar block containing the animals. The agar block containing the animals was dehydrated in graded acetones, infiltrated, and embedded in Epon-Spurr resin. Thin sections (90-100 nm) were cut with a Reichert Ultracut E microtome and stained with uranyl acetate (10 minutes) and lead citrate (2 minutes). Sections were examined and photographed using a JEOL 1200 electron microscope at 80 kV.

### 2.8 Whole genome sequencing

CB4856 males were mated with *spe-13(hc137)* and *spe-13(xy4)* mutant hermaphrodites. F2 progeny were isolated onto 24-well plates, and approximately 150 sterile animals were collected per genotype (*spe-13(hc137)* or *spe-13(xy4)* homozygous) for whole genome sequencing library preparation and analysis as described in (Krauchunas et al., 2023). Initial whole genome sequencing on the *spe-13(hc137)* allele was conducted as follows. The libraries were pooled and sequenced on a HiSeq 3000 instrument (Illumina, San Diego, CA) to at least 20-fold coverage. Variants were identified with a pipeline of BBMap https://sourceforge.net/projects/bbmap/, SAMtools (Li et al., 2009) and ANNOVAR (Wang et al., 2010). For mapping, SNP frequencies with LOESS regressions were plotted against chromosome position with R (<u>R Core Team, 2015</u> www.r-project.org) using the same parameters reported for CloudMap (Minevich et al., 2012).

### 2.9 Transgenic rescue line

The *spe-13* genomic PCR product, including 426 bp upstream and 136 bp downstream DNA, was amplified using the ROCHE Longamp PCR kit. The PCR product and a plasmid with the injection marker *myo-3p::GFP* were injected into young N2 hermaphrodites. Strains with stable extrachromosomal arrays (*asEX97*) were selected for future rescue and maintenance.

### 2.10 CRISPR/Cas9 genome editing

SunyBiotech (15F/IFC, 1 Wang Long Er Rd, Tai Jiang District, Fuzhou, Fujian, China 350004) was contracted for designing and constructing CRISPR/Cas9 genome-edited animals. To generate the *spe-13* null allele (*spe-13(syb4925)*), a stop codon was introduced immediately after the endogenous start codon followed by a deletion of 1096 base pairs of the genome (Fig. 5A). To generate *spe-13(syb6603 [spe-13::gfp])*, an in-frame GFP sequence was inserted at the C-terminus of *spe-13*, just before the endogenous stop codon. Two nucleotide changes were introduced as silent mutations at the end of *spe-13* gene to make the repaired site resistant to re-cutting by Cas9/sgRNA, changing the sequence from “AGATTTCATTGGGCAAATCGATACGCGAGAATTCACATTAAATAA” to “CGCTTTCATTGGGCAAATCGATACGCGAGAATTCACATTAAA-GFP-TAA.” All genome-edited animals were sequence-verified using two different sets of primers and backcrossed with N2 for three generations.

### 2.11 RT-PCR

N2 and *fem-1(hc17)* animals were synchronized by bleaching. Approximately 500∼600 animals from each strain were used for RNA extraction following the ZYMO Research Direct-zol™ RNA MicroPrep protocol. 1 μg of RNA was used to synthesize cDNA from each strain using the Bio-Rad iScript™ Select cDNA Synthesis Kit (Cat #1708896). Primers that amplified a 205 and 129 bp region of the *β-actin* and *spe-13* transcripts, respectively, were used to asses mRNA expression in these strains.

### 2.12 Fluorescence microscopy

For protein localization studies, spermatids and spermatozoa were imaged using a Zeiss Elyra 7 inverted microscope with a 63× water immersion objective. Zen Black software was used for reconstructing the structured illumination SIM images to produce high-resolution images.

### 2.13 Topology and structure predictions

Signal peptide presence and transmembrane topology were predicted with SignalP (version 6.0; (Teufel et al., 2022)), DeepTMHMM (version 1.0.57; (Hallgren et al., 2022) and TOPCONS2 (Tsirigos et al., 2015). Structures of *C. elegans* SPE-13 were predicted with local installations of AlphaFold 2 (version 2.3.2; (Jumper et al., 2021)) and AlphaFold 3 (version 3.0.3; (Abramson et al., 2024)) using standard databases. AlphaFold 2 was run template-free with the monomer and monomer ptm presets (five models each), and AlphaFold 3 with 1 to 6 copies of the sequence (25 models each, from five seeds). Models were assessed using the per-residue confidence score pLDDT (predicted local distance difference test), the predicted aligned error (PAE) and the predicted template modeling score (pTM) and, for oligomers, the interface pTM (ipTM) and ipSAE (version 4; (Dunbrack, 2025)). Models were superposed on the Cα atoms of amino acids (aa) 29–47, analyzed and visualized with PyMOL (version 2.5.7; Schrödinger, LLC), which was also used to generate Fig. 7A-D and 7F, G. The PAE plots in Fig. 7E and 7H were generated from the AlphaFold 3 confidence file with Matplotlib (version 3.11.2; (Hunter, 2007). Helix amphipathicity was assessed from hydrophobic moments calculated with the Eisenberg normalized consensus scale (Eisenberg et al., 1984). AlphaFold 3 version 3.0.5 was used to predict the structure of a putative fertilization synapse complex shown in Figure 7F, consisting of one copy each of the following six subunits: SPE-13 (full length: aa 1-130); SPE-36 (excluding the N-terminal signal peptide: aa 20-350); SPE-40 (excluding the N-terminal signal peptide: aa 21-483); SPE-42 (full length: aa 1-774); SPE-45 (excluding the N-terminal signal peptide and a C-terminal region predicted to be highly structurally disordered: aa 17-342); SPE-49 (full length: aa 1-772). This prediction also included N-acetylglucosamine residues at the 15 N-glycosylation sequons predicted to be extracellular and four Zn²⁺ ions, two for each of the C-terminal RING finger domains of SPE-42 and SPE-49 (Wilson et al., 2011) (25 models, from five seeds).

Equivalent predictions made with earlier AlphaFold 3 versions (from 3.0.1 onwards) gave the same overall architecture. To test whether the C-terminal truncation of SPE-45 affected the predicted arrangement, a control prediction was run with full-length SPE-45 (aa 17-492) together with SPE-13, SPE-40, SPE-42 and SPE-49 (25 models, from five seeds); SPE-36 was omitted, as it does not contact SPE-13 in any model of the six-subunit assembly. The additional C-terminal residues of SPE-45 were predicted with low confidence and contacted SPE-13 in only 7 of 25 models, and both the contacts of SPE-13 and all chain-pair ipTM values were essentially unchanged.

### 2.14 Statistics

Statistical significance was determined using either a two-tailed unpaired Student’s t-test or ANOVA, as appropriate, and analyzed with GraphPad Prism.

### 2.15 PCR primers list

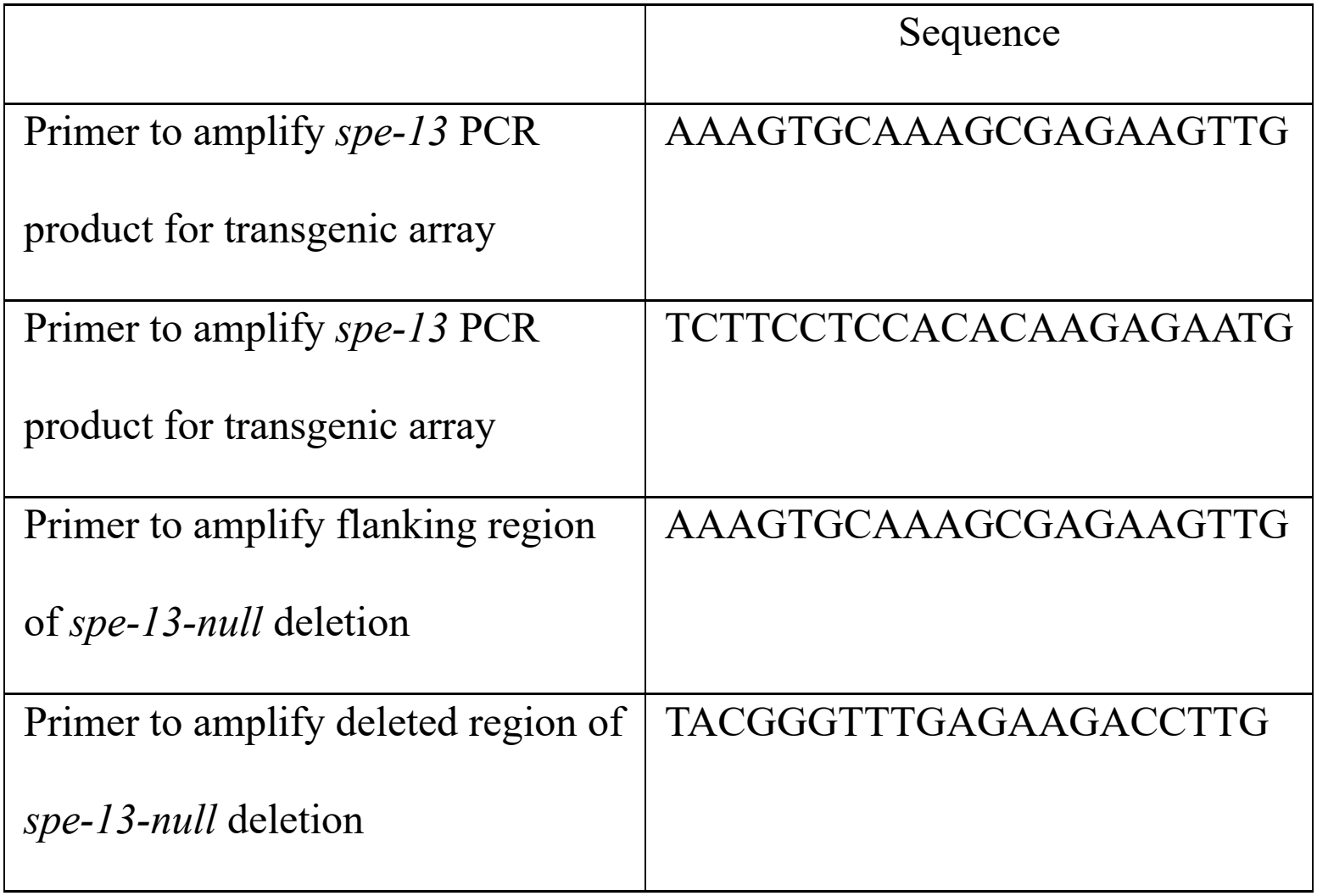
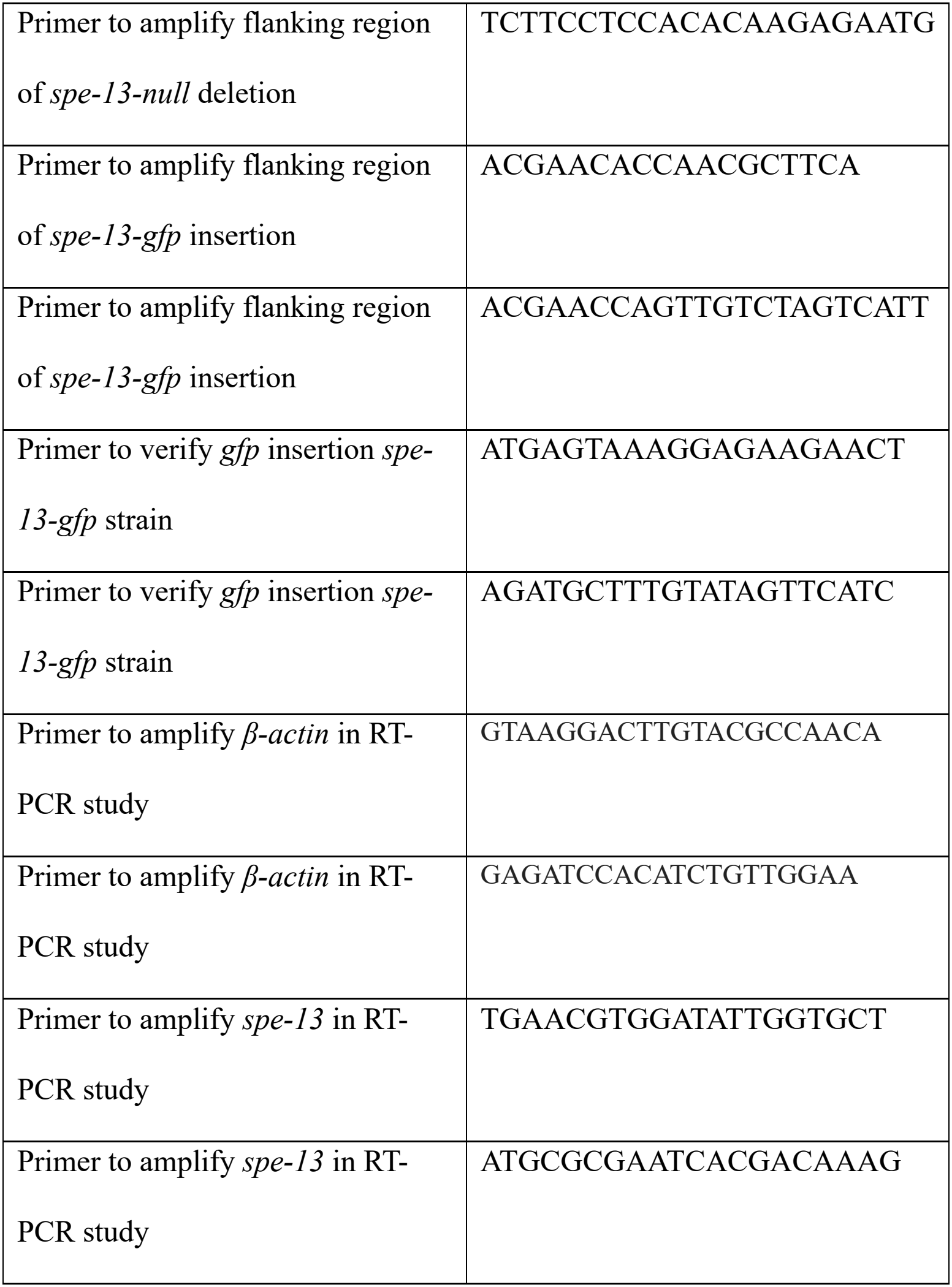

## 3. Results

### 3.1 spe-13 mutants are sterile due to a sperm-specific defect

*spe-13* mutant hermaphrodites are extremely sub-fertile when not mated with males, laying mostly unfertilized oocytes and a few embryos, even though the total number of ovulations for *spe-13* mutants appears normal (Fig. 1A, 1B and S1A). When mated with wild-type males, the fertility of *spe-13* mutant hermaphrodites can be restored (L’Hernault et al., 1988), indicating that *spe-13* mutants produce a normal germline and oocytes. A single wild-type copy of the *spe-13* gene is sufficient for full fertility as hermaphrodites heterozygous for a mutation in *spe-13* have no fertility defects (Fig. 1A). This Spe phenotype was previously reported for the *spe-13(hc137)* allele (L’Hernault et al., 1988; Singson et al., 1999). Spe hermaphrodites are self-sterile due to a sperm specific defect and can produce broods of outcross progeny when mated to wild-type males. To assess the fertility of *spe-13* mutant males, they were mated with hermaphrodites that were homozygous for the recessive *dpy-11(e224)* mutation. This allowed us to differentiate between self-progeny of the hermaphrodite (Dpy) and cross progeny sired by the male (non-Dpy). Compared to wild-type males, *spe-13* mutant males produced almost no out-cross progeny (Fig. 1C) (Singson et al., 1999). Collectively, these data suggest that the sterility of *spe-13* mutants is due to a sperm-specific defect. No additional mutant phenotypes were observed in *spe-13* mutants.

**Figure 1.**
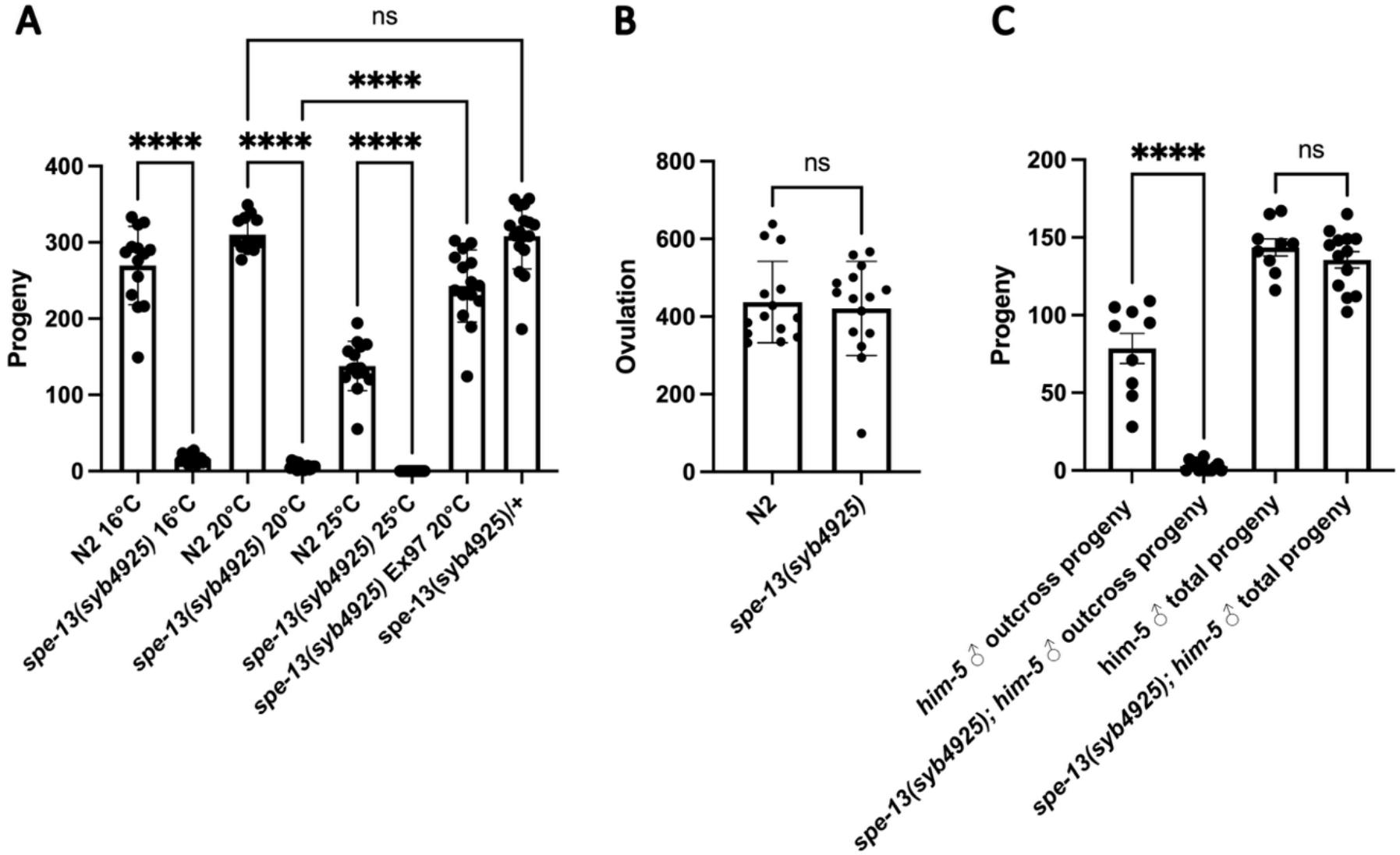
*spe-13* mutants are sterile at all temperatures due to sperm specific defect. (**A**) The fertility of N2(wild-type) and *spe-13(syb4925)* mutant hermaphrodites at different temperatures. Ex97 indicates the extra-chromosomal array that contains wild type *spe-*13 PCR product. Each dot represents the total progeny produced by a single hermaphrodite. (**B**) Total ovulation of N2 hermaphrodites and *spe-13(syb4925)* hermaphrodites at 20 °C. Each dote represents the all the ovulation events throughout each hermaphrodite’s lifetime. (Error bars represent the standard deviation [SD]. Two-tailed unpaired Student’s t-test, ****p<0.0001) In all experiments, n>10. (**C**) The fertility of *him-5(e1490)* and *spe-13(syb4925)* mutant males. Each dot represents the out-cross progeny produced by *dpy* hermaphrodite when mated with indicated males or total amount of progeny produced by *dpy* hermaphrodite after mating. (Error bars represent the standard deviation [SD]. One-way ANOVA, ****p<0.0001).

### 3.2 spe-13 mutants have defects in fertilization

Light microscopy and DAPI staining showed that sperm were present in the spermathecae of 1-day adult *spe-13* mutant hermaphrodites, and the amount of sperm appeared comparable to wild-type controls (Fig. 2A-F and S2A-G). However, unlike in wildtype, no developing embryos were observed in the uteri of *spe-13* mutants (Fig. 2A-F and S2A-B). DAPI staining showed that the uteri were instead filled with endomitotic oocytes (Fig. 2F and S2L). Endomitotic eggs result from DNA replication in unfertilized oocytes without proper chromosome segregation, due to the absence of centrosomes typically provided by sperm upon entering the oocyte (Geldziler et al., 2011).

**Figure 2.**
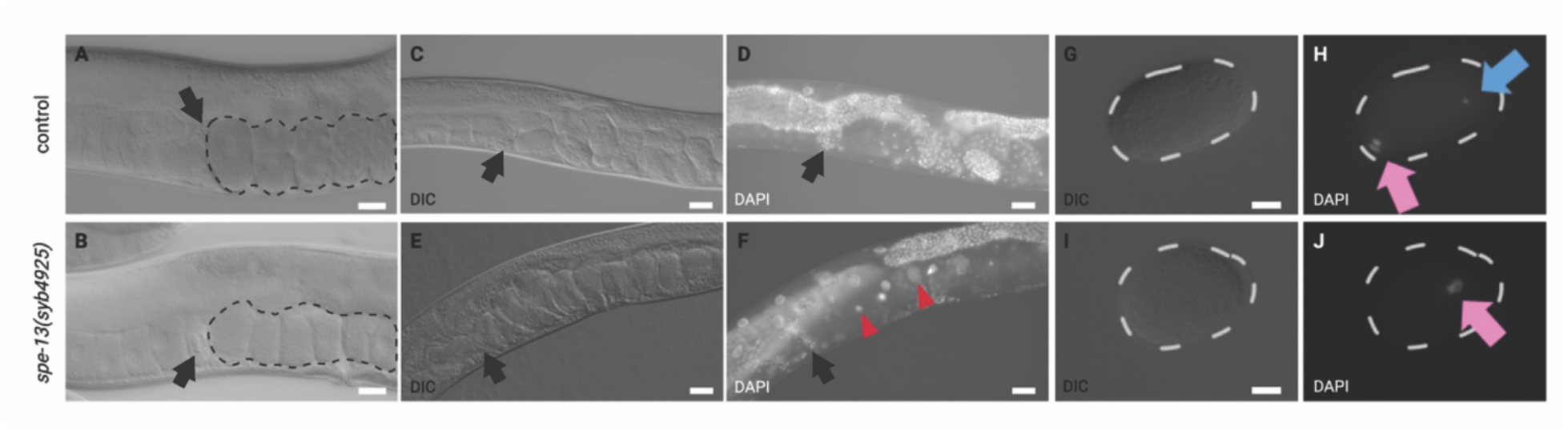
Sperm from *spe-13* mutants fail to fuse with oocytes. (**A-B**) Nomarski differential interference contrast (DIC) images of N2 hermaphrodite (**A**) and *spe-13(syb4925)* hermaphrodite (**B**). Arrows indicate spermatheca. Dashed areas indicate developing embryos in N2 uterus and unfertilized oocytes in *spe-13(syb4925)* uterus. Scale bar, 20 µm. (**C-F**) DIC and fluorescence images of DAPI stained N2 hermaphrodite (**C-D**) and *spe-13(syb4925)* hermaphrodite (**E-F**). Arrows indicate spermatheca. Red arrowheads in (**F**) indicate endomitotic nuclei of the eggs in the uterus. Scale bar, 20 µm. (**G-J**) DIC and fluorescence images of DAPI stained dissected eggs from N2 hermaphrodites (**G-H**) and *spe-13(syb4925)* hermaphrodites (**I-J**). Pink arrows indicate oocyte DNA and blue arrow indicates sperm DNA inside the oocyte. The dashed line indicates the outline of the cell. Scale bar, 10 µm.

We next dissected eggs that had just passed through the spermatheca from the uteri of wild-type and *spe-13* mutant hermaphrodites and DAPI stained them to assess the DNA content. In all eggs dissected from *spe-13* mutant hermaphrodites only oocyte DNA was observed (Fig. 2I-J and S2J-K). In contrast, both sperm and oocyte DNA were present in wild-type eggs from the same position (Fig. 2G-H and S2H-I). This indicates that *spe-13* mutant sperm fail to fuse with oocytes despite contact with oocytes in the spermatheca.

### 3.3 Loss of spe-13 does not impact sperm morphology

Since *spe-13* mutants are sterile due to the sperm’s inability to fertilize oocytes, we sought to determine whether defects occur during spermatogenesis or spermiogenesis. To investigate this, spermatids from *spe-13* mutant males were dissected and compared with those from wild-type males. No morphological differences were observed between *spe-13* mutant and wild-type spermatids (Fig 3A-B) (L’Hernault et al., 1988), indicating that spermatogenesis is not affected in *spe-13* mutants.

**Figure 3.**
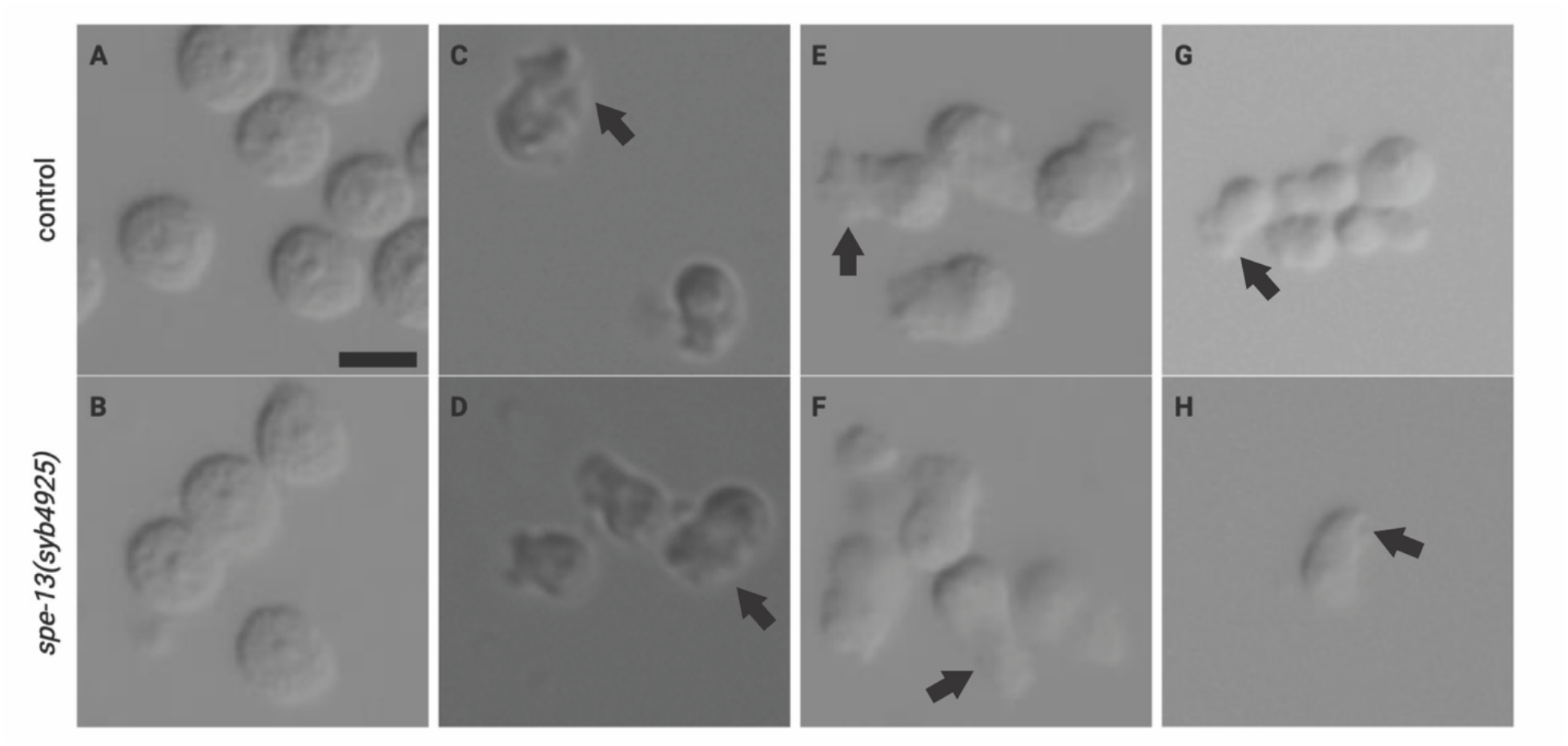
*spe-13* mutants produce morphologically normal sperm. (**A-B**) DIC images of *him-5(e1490)* (**A**) and *spe-13(syb4925); him-5(e1490)* (**B**) male spermatids. Males were dissected and spermatids were released in sperm media for imaging. (**C-D**) DIC images of in vitro activated *him-5(e1490)* (**C**) and *spe-13(syb4925); him-5(e1490)* (**D**) male spermatozoa. Males were dissected and the spermatids were in vitro activated with Pronase. (**E-F**) DIC images of in vivo activated *him-5(e1490)* (**E**) and *spe-13(syb4925); him-5(e1490)* (**F**) male spermatozoa. Males with indicated genotypes were mated with same genotype hermaphrodites and the hermaphrodites were dissected next day for imaging. (**G-H**) DIC images of in vivo activated *him-5(e1490)* (**G**) and *spe-13(syb4925); him-5(e1490)* (**H**) hermaphrodite spermatozoa. Hermaphrodites were isolated at L4 stage and dissected next day for imaging. Scale bar, 5 µm. Arrows indicate example pseudopods in spermatozoa.

Subsequently, we examined whether these spermatids were capable of spermiogenesis, also known as sperm activation, into motile spermatozoa with pseudopods. We treated spermatids from males with pronase that is a well-established in vitro activator of *C. elegans* sperm (Shakes and Ward, 1989). The *spe-13* mutant spermatids were successfully activated into morphologically normal spermatozoa with pseudopods, like wild-type sperm (Fig. 3C-D and S2C). To examine if this process also occurs in vivo, *spe-13* mutant males were crossed with *spe-13* mutant hermaphrodites. Spermatids from the male undergo spermiogenesis when mixed with seminal fluid proteins during copulation (Ellis and Stanfield, 2014). When dissecting sperm from these mated hermaphrodites, the morphology and presence of pseudopods was comparable to the wild-type control (Fig. 3E-F and S2C). Hermaphrodite-derived sperm are typically smaller than male derived sperm reflective of the competitive advantage of male-derived sperm (LaMunyon and Ward, 1998). When dissecting *in vivo* activated hermaphrodite-derived sperm directly from the spermatheca of unmated hermaphrodites we observed no morphological defects in the *spe-13* mutants (Fig. 3G-H). We examined sperm from *spe-13(hc137)* hermaphrodites with electron microscopy (Fig. S2D-E). There were no morphological differences from wild type spermatozoa and we were able to detect normal MO fusion with the plasma membrane as noted in previous studies (L’Hernault et al., 1988). These results indicate that spermiogenesis is not affected in *spe-13* mutants. From these findings we conclude that *spe-13* mutants produce morphologically normal sperm with no defects in spermatogenesis or spermiogenesis.

### 3.4 spe-13 is not required for sperm motility

Since sperm from *spe-13* mutants exhibit normal morphology, we next wanted to determine if these sperm are motile by assessing the sperm’s ability to migrate to the spermatheca. When *spe-13* mutant males were mated with *fem-1* mutant hermaphrodites (that lack endogenous sperm) we observed that sperm were successfully transferred and they migrated from the uterus to maintain a population in the spermatheca, like wild-type sperm (Fig. 4A-D and S2F-G). Male-derived *spe-13(hc137)* mutant sperm could also be tracked to the spermatheca of mated hermaphrodites with SYTO-17 vital dye staining methods (Fig. S2M-N) (Singson et al., 1998). These findings are consistent with our previous observation that *spe-13* does not impact spermiogenesis and show that the active, pseudopod-bearing sperm from these mutants are motile and migrate to the proper site of fertilization within the hermaphrodite reproductive tract. Further, previous sperm competition experiments (Singson et al., 1999) showed that once they reach the spermatheca, sperm from *spe-13* mutant males can outcompete hermaphrodite-derived sperm despite functionally severe subfertility.

**Figure 4.**
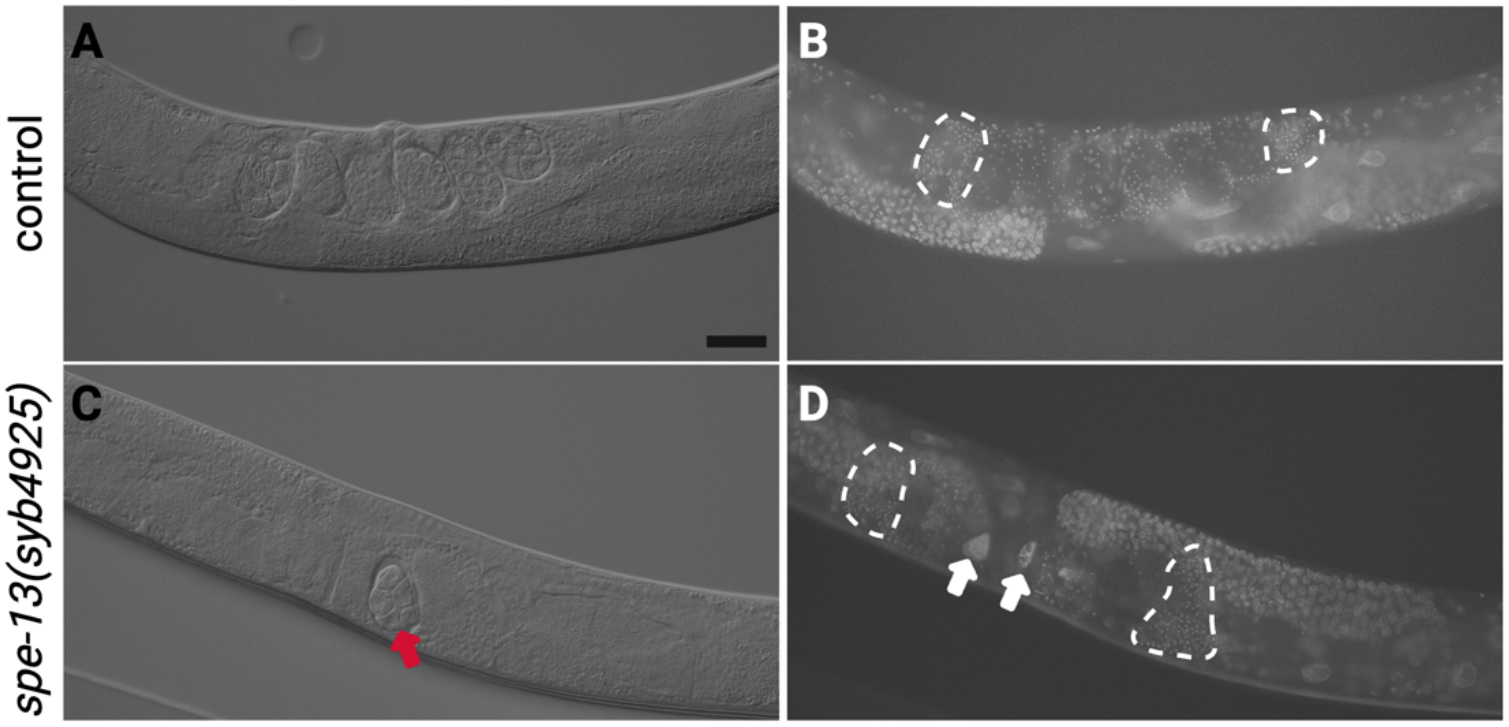
Sperm from *spe-13* mutants have normal motility and migratory behavior. (**A-D**) *him-5(e1490)* and *spe-13(syb4925); him-5(e1490)* male spermatozoa are motile. Indicated males were mated with *fem-1(hc17)* mutant hermaphrodites overnight. *fem-1* hermaphrodites were then DAPI stained. White dashed areas (**B,D**) indicate male sperm (small bright dots) in the hermaphrodite spermatheca. Red arrow (**C**) indicates occasionally fertilized embryos in a *fem-1* mutant uterus after mating with *spe-13(syb4925); him-5(e1490)* males. White arrows (**D**) indicate unfertilized endomitotic oocytes in *fem-1* mutants’ uterus after mating with *spe-13(syb4925); him-5(e1490)* males. Scale bar, 40 µm.

### 3.5 spe-13 encodes a small protein that contains a single transmembrane domain

To identify the genomic locus of *spe-13* on chromosome I, we employed the SNP-mapping by whole genome sequencing approach (Doitsidou et al., 2010). Our analysis pinpointed the ORF *R06A10.5* as the sole potential candidate within the mapped region. Sanger sequencing revealed that *spe-13(hc137)* harbors a G to A splice acceptor variant at the beginning of the third intron, while *spe-13(xy4)* contains a C to T change in the fourth exon, resulting in a premature stop codon (Fig. 5A). PCR amplification of the *R06A10.5* genomic region enabled us to rescue the sterile phenotype of *spe-13* mutants with an extrachromosomal array containing the *R06A10.5* genomic PCR product (*spe-13(syb4925)Ex97*, Fig. 1A). Consistent with the observed phenotypes, we could only detect expression of *spe-13* mRNA in *C. elegans* that have sperm present (Fig. 5B).

**Figure 5.**
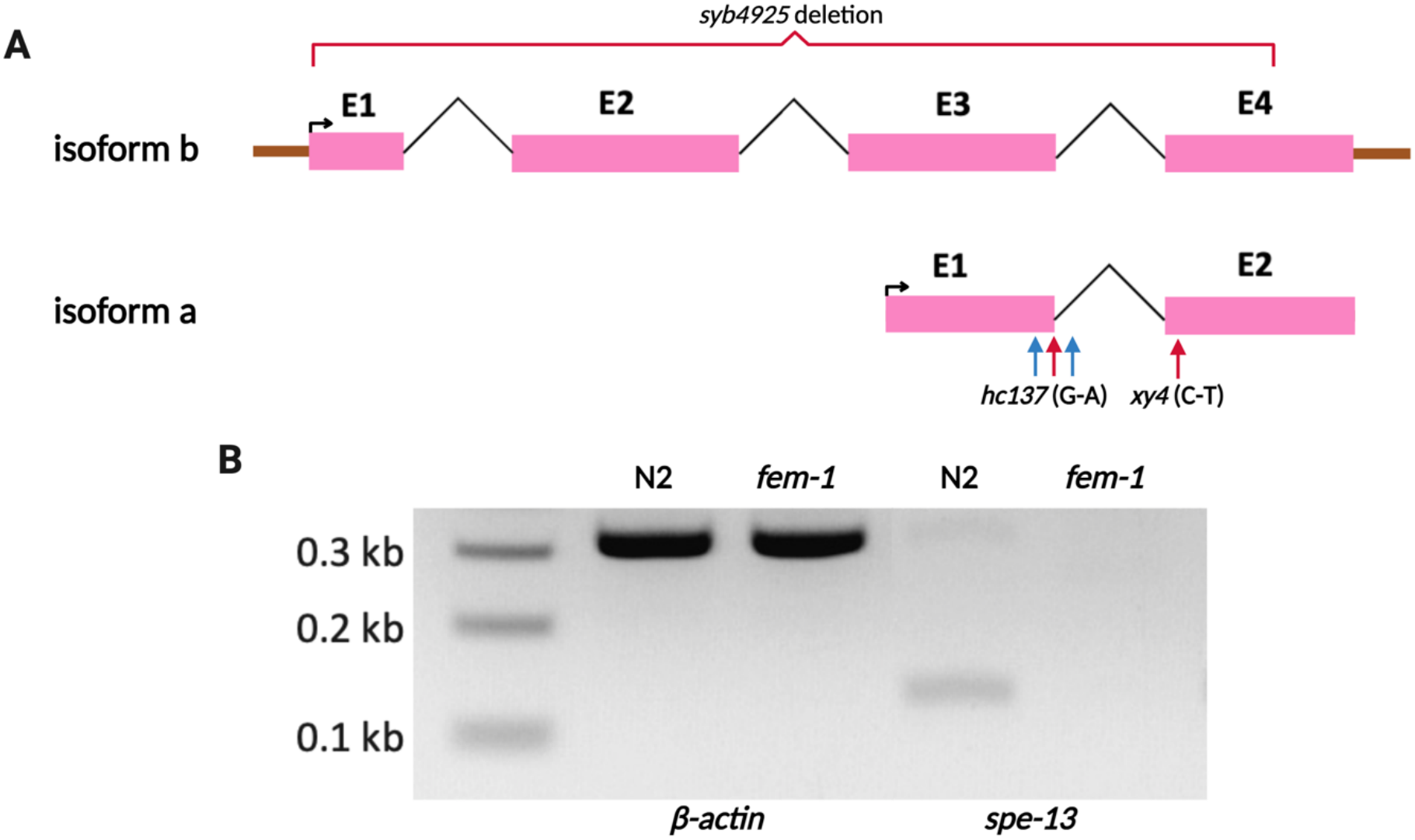
*spe-13* gene structure and mutants. (**A**) DNA structure of *spe-13*. *spe-13* gene contains four exons and three introns. Pink boxes represent exons. Red bracket indicates the deleted sequence area in the *syb4925* allele. Red arrows indicate the location of the mutations in *hc137* and *xy4* allele. Blue arrows indicate the alternative splicing sites created in *hc137* allele. (**B**) Reverse transcription-PCR (RT-PCR) results of N2 and *fem-1* hermaphrodites. Mutations in *fem-1* results in no sperm production. β*-actin* and *spe-13* mRNA expression were tested in indicated strains.

The *spe-13* gene encodes two isoforms according to WormBase. The longer isoform encodes a protein of 130 amino acids featuring a single predicted transmembrane domain near the N-terminus and a larger cytoplasmic tail, while the predicted shorter isoform encodes just the 60 C-terminal amino acids of the longer isoform. We can only detect the longer isoform by RT-PCR (Fig. 5B). The theoretical shorter isoform is likely an artifact of cDNA cloning during library construction and/or a miscall by GeneFinder predictions (Kohara, 1996; Reboul et al., 2001). If the short isoform does exist, all known mutations would impact the protein products of both isoforms (Fig. 5A). Homology searches (BLASTp, PSI-BLAST) revealed that *spe-13* does not have any obvious homologs outside of the nematode family (Fig. S1B).

To investigate the function and structure of SPE-13, we compared the potential protein products expressed by the different alleles. We observed two *R06A10.5* transcripts present in the *spe-13(hc137)* mutant and identified two alternative splice acceptor sites, a consequence of the loss of the native splicing site in this mutant (Fig. 5A, S3). Therefore, both *spe-13(hc137)* and *spe-13(xy4)* are predicted to express putative SPE-13 proteins with defects only at the C-terminus (Fig S3). In contrast, the *spe-13(syb4925)* allele should express no SPE-13 protein. Since the subfertility observed in *spe-13(hc137)* and *spe-13(xy4)* mutants are like that of *spe-13(syb4925)* mutants, we hypothesize that the C-terminus of SPE-13 may be crucial for its function during fertilization.

### 3.6 SPE-13 localizes to the membranous organelles (MOs) in spermatids and fused MOs, the cell body and pseudopod membrane of activated spermatozoa

To determine where the SPE-13 protein localizes in sperm, we used CRISPR/Cas9 mediated genome editing to endogenously tag SPE-13 with GFP at the C-terminus (Fig. S3). This endogenous tag did not alter the function of the protein, as the *spe-13::gfp* tagged strain produced the same number of offspring as wild type (Fig. S4).

We first examined the localization of SPE-13 in spermatids. SPE-13 localized to the periphery of the cell cortex (Fig. 6A-B), a pattern consistent with other key fertilization molecules known to localize to membranous organelles (MOs) in spermatids (Elango et al., 2026; Krauchunas et al., 2023; Mei et al., 2023; Xu and Sternberg, 2003; Zuo et al., 2023). We used SPE-38 as an MO marker to confirm if SPE-13 also localizes to the MOs (Zuo et al., 2023). We observed colocalization of SPE-13 and SPE-38, indicating that SPE-13 is indeed present within the MOs in spermatids (Fig. 6E-G). The incomplete overlap of these proteins may be due to either the possibility that different proteins cannot occupy the same location simultaneously or that SPE-13 and SPE-38 localize to distinct substructures within the MOs, which include the head, collar, and tail regions (Geldziler et al., 2006). There may also be some slight movement of these live cells during image collection as well as differing intensity fluorescent signals from tagged molecules.

**Figure 6.**
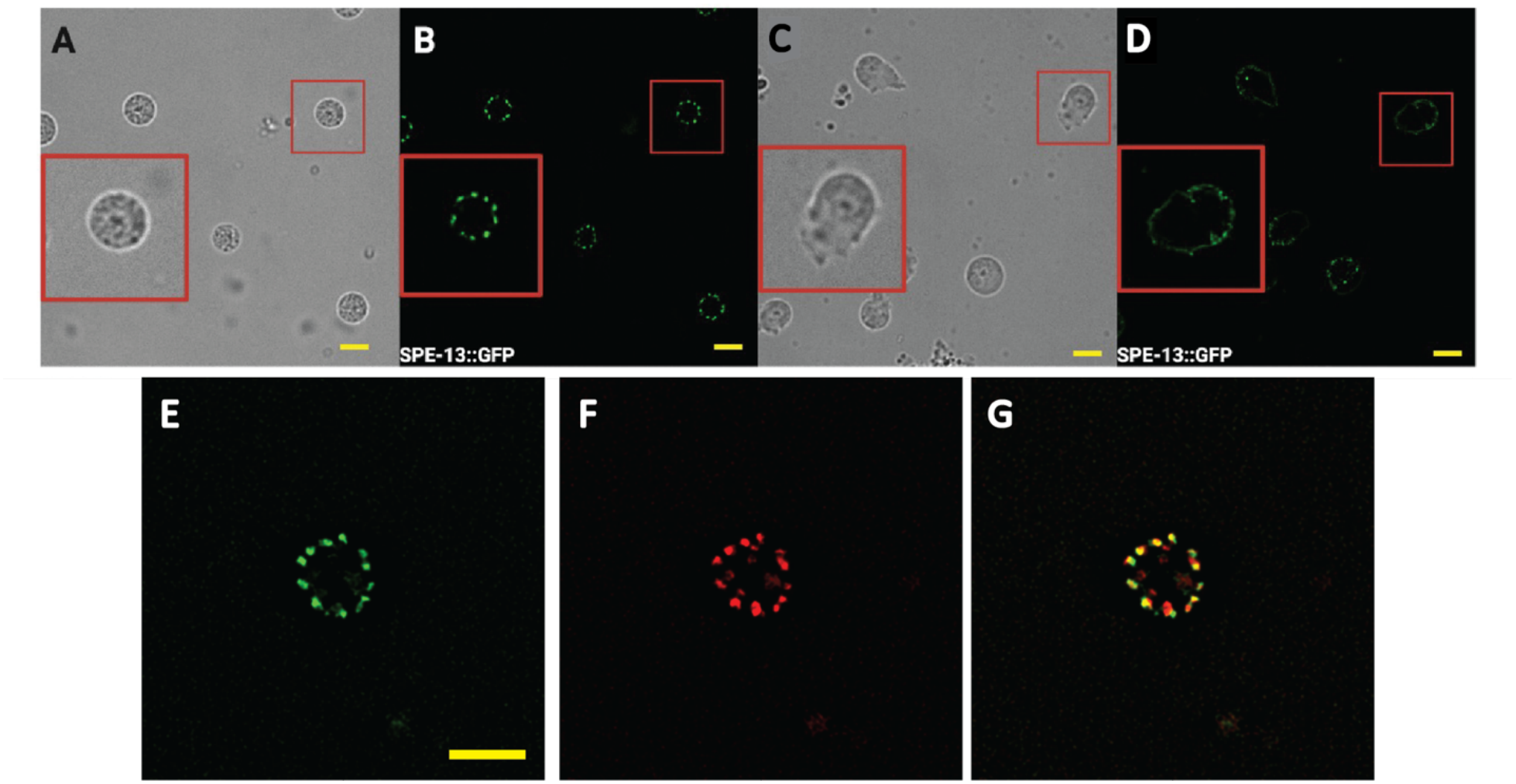
Localization of SPE-13 in spermatids and spermatozoa. (**A-B**) Localization of SPE-13 in the spermatids. (**A**) indicates the bright field of the male spermatids and (**B**) represents the single confocal section of the corresponding GFP channel. (**C-D**) Localization of SPE-13 in the spermatozoa. (**C**) indicates the bright field of the spermatozoa and (**D)** represents the single confocal section of the corresponding GFP channel. Red boxes indicate the insets of areas of interest. Yellow scale bars, 5 µm. (**E-G**) Co-localization of SPE-13 and SPE-38 in the spermatids. Single confocal section of either GFP channel (**E**), wrmScarlet channel (**F**) or merge (**G**) of two channels are shown. Pearson’s Coeffeciency, r=0.628. Yellow scale bar, 5 µm.

We next examined SPE-13 localization in activated spermatozoa. Previous studies have shown that sperm proteins required for fertilization that are packed within membranous organelles (MOs) in spermatids can be found on the plasma membrane after spermiogenesis (Krauchunas et al., 2023; Mei et al., 2023; Xu and Sternberg, 2003; Zuo et al., 2023). To investigate the localization of SPE-13 in spermatozoa, we mated *spe-13::gfp* males with *spe-13::gfp* hermaphrodite siblings. When we examined these *in vivo* activated spermatozoa dissected from these mated hermaphrodites and we observed that SPE-13 was distributed across the cell body membrane and pseudopod membrane, with some bright puncta representing some SPE-13 remaining in the fused MOs (Fig. 6C-D). This distribution pattern is the same as SPE-38, SPE-36, SPE-40, and SPE-51, all of which are sperm proteins required for fertilization (Chatterjee et al., 2005; Elango et al., 2026; Krauchunas et al., 2023; Mei et al., 2023).

### 3.7 Predicted topology and structure of SPE-13

SignalP (Teufel et al., 2022) and DeepTMHMM (Hallgren et al., 2022) indicate that SPE-13 does not contain a signal peptide, in agreement with TOPCONS2 (Tsirigos et al., 2015), which predicts a single transmembrane helix (aa 27-47) with the N-terminus outside when on the plasma membrane. Consistently, AlphaFold (Abramson et al., 2024; Jumper et al., 2021) predicts the following regions (Fig. 7): two short N-terminal helices (aa 6-15, 17-28); a long α-helix (aa 29-62) with a bend of ∼30° around aa 47-48, whose first part (aa 29-47) spans the membrane (and is henceforth referred to as TM helix) and whose second part (extension, aa 48-62) lies in the cytoplasm; a helical hairpin (aa 63-108), formed by two cytoplasmic helices (aa 64-76, 86-107) connected by a short loop; and a partially helical C-terminal tail. The long helix and the hairpin are predicted with high confidence (pLDDT mostly >80), whereas the first N-terminal helix is predicted with lower confidence (pLDDT ∼67-71) and its orientation relative to the long helix is variable, unlike that of the second helix. The latter is amphipathic and, in the models, lies nearly parallel to the membrane plane at the extracellular side of the transmembrane helix, with its hydrophobic face toward the membrane. The C-terminal tail packs against the hairpin in most models but not in all. AlphaFold 3 predictions with two to six copies of SPE-13 gave no confident interfaces (ipTM ≤0.19 in all models; ipSAE 0 for the top model of each run) and lower overall confidence than the monomer and therefore do not support oligomerization.

**Figure 7.**
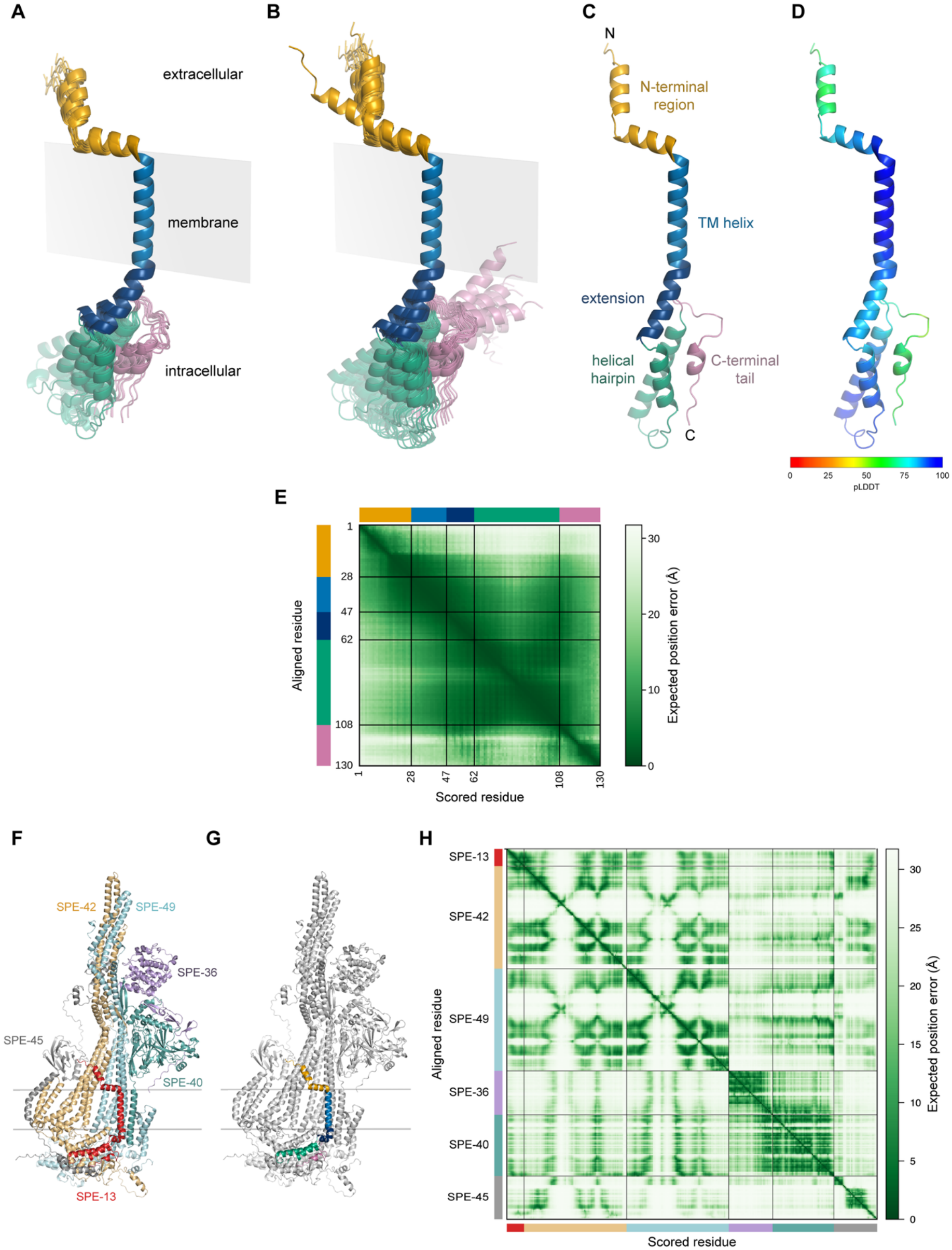
Predicted structure of SPE-13 and its position within a putative fertilization synapse complex. (**A-B**) All ten AlphaFold 2 models (five each from the monomer and monomer_ptm presets) (**A**) and all 25 AlphaFold 3 models (five seeds, five samples each) (**B**), superposed on the Cα atoms of residues 29-47. Models are colored by region: N-terminal region (residues 1-28, orange), transmembrane (TM) helix (29-47, blue), cytoplasmic extension of the TM helix (48-62, dark blue), helical hairpin (63-108, green) and C-terminal tail (109-130, pink). The gray plane marks the approximate position of the hydrophobic core of the membrane (30 Å thick, centered on the hydrophobic center of the TM helix and conventionally drawn perpendicular to it); the models contain no membrane, and the extracellular and intracellular sides indicate the predicted topology (N-terminus extracellular). Because the models are superposed on the TM helix, the spread of the N-terminal region, helical hairpin and C-terminal tail shows how much the predictions differ in the positions of these elements relative to the TM helix. (**C**) Top-ranked AlphaFold 3 model, colored as in panels A and B. N and C, termini. (**D**) The same model colored by pLDDT, from red (0) to blue (100). (**E**) Predicted aligned error (PAE) of the same model; colored bars indicate the regions shown in A-C. (**F**) Top-ranked AlphaFold 3 model of a putative fertilization synapse complex, comprising one copy each of SPE-13, SPE-36, SPE-40, SPE-42, SPE-45 and SPE-49, viewed in the plane of the membrane and colored by subunit as indicated. Gray lines mark the approximate membrane boundaries, drawn as a 30 Å slab normal to the best-fit plane through the hydrophobic centers of the transmembrane helices of the complex. N-glycans and Zn²⁺ ions are omitted for simplicity. (**G**) Same view as in panel F, with all subunits in light gray except SPE-13, which is colored by region as in panels A-C and E. (**H**) PAE of the top-ranked model shown in panels F and G. Colored bars along the axes delimit the subunits, colored as in panel F. Only protein residues are plotted; N-glycan and Zn²⁺ tokens are omitted.

The size and topology of SPE-13, as well as the presence of helical elements in its cytoplasmic region, are reminiscent of fusion-associated small transmembrane (FAST) proteins, a family of fusogens encoded by fusogenic reoviruses (Duncan, 2019; Shmulevitz and Duncan, 2000; Top et al., 2005). FAST proteins are single-pass membrane proteins of ∼100-150 aa with a short extracellular N-terminus and a larger cytoplasmic region that contains helical elements (Corcoran and Duncan, 2004; Dawe et al., 2005; Duncan, 2019; Read et al., 2015). They show high sequence variation and are thought to work with surrogate adhesins such as cadherins to mediate cell-cell fusion (Duncan, 2019; Salsman et al., 2008). The resemblance to SPE-13 is, however, limited to overall architecture: SPE-13 lacks the N-terminal myristoylation site required by reptilian reovirus p14 and baboon reovirus p15 FAST proteins (Corcoran and Duncan, 2004; Dawe et al., 2005), and a direct function for SPE-13 in gamete fusion in *C. elegans* remains to be tested.

## 4. Discussion

After more than 30 years since the first *spe-13* allele was isolated, we were able to identify the genomic locus of *spe-13* using current whole genome sequencing techniques. The *spe-13* gene resides on the tip of chromosome I, near the telomere region, which complicated the use of traditional cloning strategies for mapping this gene. Our comprehensive phenotypic analysis of multiple *spe-13* alleles shows that *spe-13* mutants exhibit sperm specific fertilization defects. The mutant sperm localize to the spermatheca and encounter fertilizable oocytes. Despite having normal morphology and motility these sperm fail to fertilize the oocyte. In spermatids, SPE-13 localizes to the MOs near the periphery of the membrane surface, consistent with the localization patterns of other essential fertilization molecules (Elango et al., 2026; Krauchunas et al., 2023; Mei et al., 2023; Xu and Sternberg, 2003; Zuo et al., 2023). This result is further supported by the co-localization of SPE-13 with another confirmed MO component, SPE-38. Upon sperm activation, some SPE-13 redistributes to the plasma membrane of the spermatozoa.

The *spe-13* gene encodes a small 130 amino acid protein yet plays a major role in *C. elegans* fertilization. However, SPE-13 is not the first small protein shown to play crucial roles during fertilization. Across various species, small proteins facilitate sperm-egg fusion. In mammals, small proteins FIMP (mature protein 88 amino acids) and SOF1 (mature protein 78 amino acids) are essential for sperm-egg fusion (Fujihara et al., 2020; Noda et al., 2020). Similarly, in fish, the small protein Bouncer (mature protein 107 amino acids) on the zebrafish egg surface facilitates initial sperm-egg binding (Gert et al., 2023). The mature forms of these three proteins are between 78-107 amino acids. Here, we present SPE-13 as another example of a small protein that plays an essential role in fertilization, in this case in *C. elegans*. These examples highlight the significance of small proteins in ensuring successful fertilization across different species.

As a membrane protein present on the sperm surface, SPE-13 may be an important component of the recognition, binding, and/or fusion processes between sperm and egg. Currently, we do not have evidence specifying the exact role(s) SPE-13 plays in these processes. However, in analyzing the structure of SPE-13, Fusion-Associated Small Transmembrane Proteins (FAST proteins) came to our attention. FAST proteins are the smallest nonenveloped viral membrane fusion proteins, evolved specifically to induce cell-to-cell membrane fusion rather than virus-cell fusion (Duncan et al., 1996). The FAST proteins are responsible for nonenveloped viruses that induce syncytium formation (Boutilier and Duncan, 2011). We found that SPE-13 and FAST proteins share similar topologies. Both SPE-13 and FAST proteins are Type I single transmembrane proteins with relatively large cytoplasmic C-terminal tails. Since MOs originate from the ER/Golgi complex in primary spermatocytes, SPE-13 traffics through the ER/Golgi to the plasma membrane, which parallels how FAST proteins traffic to the host cell plasma membrane (Parmar et al., 2014).

We were able to identify *spe-13* homologues in other nematode species (Fig. S1B). This led us to consider the evolutionary origins of *spe-13* in nematodes. There are emerging hypotheses of the domestication of viral genes into reproductive processes. For instance, the Syncytin-1 and Syncytin-2 proteins that are crucial for placental development were captured from ancient retroviral envelope genes (Dupressoir et al., 2012) and PEG10 and RTL1, which are required for fetal-maternal interfaces are derived from retrotransposons or retroviruses (Shiura et al., 2023; Shiura et al., 2021). Perhaps an ancient viral infection in ancestral nematodes led to the capture of a viral *spe-13/*FAST-like gene and a function in facilitating sperm-egg fusion (Sowa et al., 2020). Although we have identified some similarities between SPE-13 and FAST family proteins, their evolutionary relationships and origins will require further investigation. However, we find it attractive to hypothesize that SPE-13 has fusogenic properties that help facilitate sperm-egg fusion during fertilization in *C. elegans*. Future *in vivo* and *in vitro* fusion assays would be needed to validate this hypothesis.

To consider how SPE-13 might be arranged within the context of a fertilization synapse complex, we used AlphaFold 3 to predict the structure of an assembly containing SPE-13 together with five other proteins required for *C. elegans* fertilization: SPE-36, SPE-40, SPE-42, SPE-45 and SPE-49 (Fig. 7F) (additional SPE/FER subunits were initially included, but were inconsistently placed and have thus been omitted here). Because the stoichiometry of such a complex is unknown, we modelled a single copy of each subunit; as this is a significant assumption, the arrangement described below should be strictly regarded as a working hypothesis. With this caveat, the same overall architecture was obtained in all 25 models generated from five independent seeds. SPE-42 and SPE-49 form an extensively intertwined heterodimer, approximately 250 Å long (chain-pair ipTM 0.50, ipSAE 0.43; here and below, values are for the top-ranked model), whose interface runs the whole height of the assembly from the cytoplasmic face to the tip of the extracellular region. This closely recalls the ∼260 Å-long mace-shaped heterodimer predicted for their human orthologues DCST1 and DCST2 (Elofsson et al., 2024), suggesting that the architecture of this module is conserved. The other subunits are arranged around this core. SPE-40 packs against SPE-49 through both its ectodomain and its single transmembrane helix (0.63, 0.46). The SPE-40 ectodomain also binds SPE-36 (0.64, 0.54), which has no transmembrane segment and lies entirely on the extracellular side of the membrane. SPE-45 packs along SPE-42 (0.44, 0.38).

SPE-13 is positioned at the membrane, in contact with SPE-42, SPE-40 and SPE-45. In every model, the first part of its long central helix lies within the same membrane slab as the transmembrane helices of SPE-42, SPE-49, SPE-40 and SPE-45, whose hydrophobic centers closely match that of SPE-13. This independently supports the assignment of this region as the transmembrane segment of SPE-13 and the topology shown in Fig. 7A-B, since the TM helix was placed in register with the other subunits without this being imposed. SPE-13 mainly interacts with SPE-42, their interface having the highest chain-pair ipTM in the complex (0.75, with ipSAE 0.46); these contacts are made largely by the cytoplasmic region C-terminal to the transmembrane helix. SPE-13 also contacts the cytoplasmic region of SPE-45 and, through its TM helix, the transmembrane helix of SPE-40; on the other hand, its contacts with SPE-49 are limited (0.58, 0.13) and it never contacts SPE-36 in any of the 25 models. Without overinterpreting the details of the present prediction, we note that the region of SPE-13 altered in the *spe-13(hc137)* and *spe-13(xy4)* mutants falls within the part of the protein that is predicted to engage several other subunits of the complex, which may account for why these alleles behave like the null.

In conclusion, the identification and functional analysis of SPE-13 enhance our understanding of the molecular mechanisms underlying fertilization in *C. elegans*. Alongside other identified genes whose loss of function result in identical phenotypes, the study of *spe-13* contributes to our knowledge of the fertilization synapse on the sperm surface. Binding assays, structural determination, and structure function analysis of the growing cohort of proteins will ultimately be required to validate any deep-learning-predicted complex. Continued exploration of the *spe-13* gene and its protein function will deepen our understanding of the conserved processes governing fertilization across the animal kingdom.

## Acknowledgements

We would like to note the passing of our good friend and colleague Andy Golden who is a posthumous author on this paper. He has been dearly missed. We thank the imaging core at the Waksman Institute Shared Imaging Facility, Rutgers, The State University of New Jersey for the microscopy service. We thank Nanci Kane for her insights and support with confocal microscopy, instrument training, and data optimization. We would like to thank Steve L’Hernault for mentorship to A.W.S. and T.L.K. when they were postdocs. We would also like to thank all the members (past and present) of the Singson lab, and colleagues at Waksman Institute, Rutgers, The State University of New Jersey for their invaluable intellectual contributions and insights and efforts on experimental dead ends that impacted the trajectory of this project. We thank the CGC, funded by NIH Office of Research Infrastructure Programs (P40 OD010440) for worm strains.

## Author contributions

Conceptualization, A.W.S., A.R.K., Y.Z., L.J.; Methodology, Y.Z., P.K., I.C., H.W., E.P., B.Y.K., H.S., S.S., M.M., L.J., A.W.S., T.L.K, K.A.M., E.G., A.R.K.; Investigation, Y.Z., L.J., M.M, A.G, K.A.M; Writing – original draft, Y.Z., A.S., A.R.K.; Writing – review & editing, A.W.S., A.R.K., Y.Z. S.S., E.G., L.J.; Supervision, A.W.S., A.R.K., A.G., L.J., Funding acquisition, A.W.S., A.R.K., L.J.

## AI declaration

During the preparation of this work several of the co-authors used AlphaFold 2 and 3 (Google Deepmind) for protein structure prediction and Claude (Anthropic) and ChatGPT (Open AI) for some of their text polishing. After using these tools, writing and editing authors reviewed and edited the content as needed and take full responsibility for the content of the present manuscript. All authors approved of the draft of the manuscript.

---

**Figure S1.**
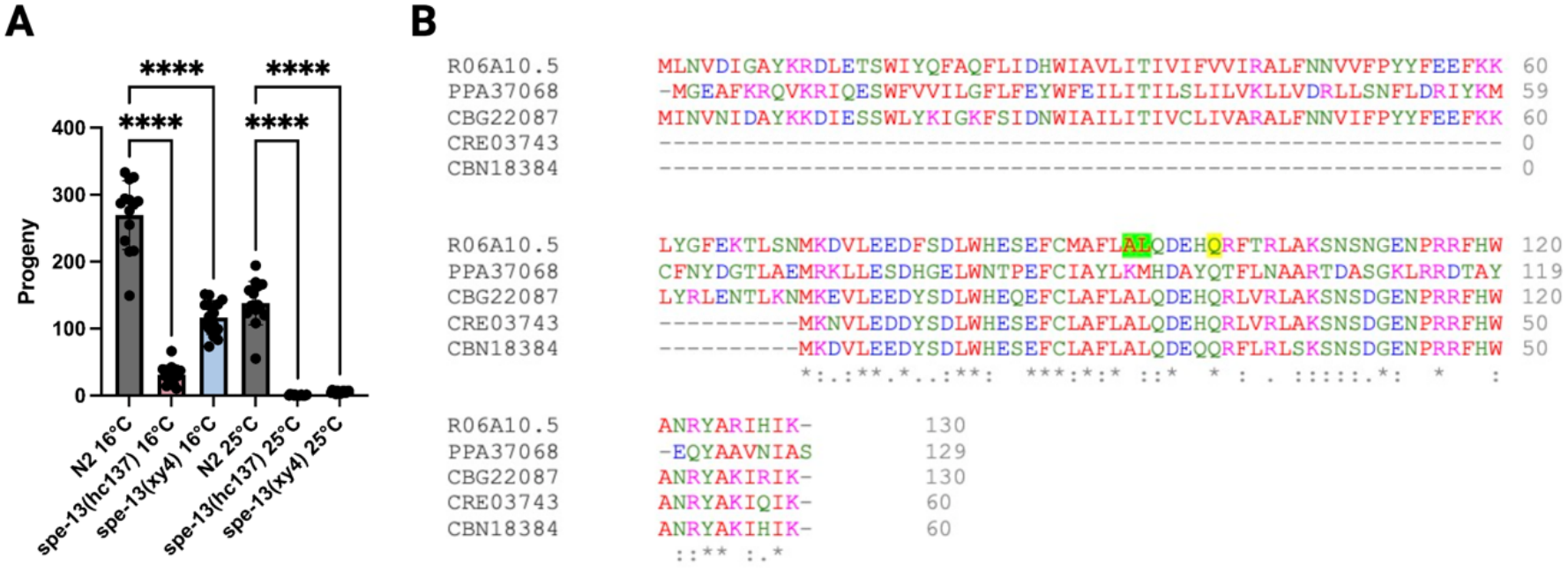
Additional analyses for *spe-13*. (**A**) The fertility of N2, *spe-13(hc137)* and *spe-13(xy4)* mutant hermaphrodites at different temperatures. Each dot represents the total progeny each hermaphrodite produces. (Error bars represent the standard deviation [SD]. n≥10, one-way ANOVA, ****p<0.0001). (**B**) Amino acid sequence alignment of *spe-13* in different nematode species. Green and yellow highlights mark each indicates the *spe-13(hc137)* and *spe-13(xy4)* mutation sites in *C. elegans* respectively. R06A10.5, *C. elegans*. PPA37068, *P. pacificus*. CBG22087, *C. briggsae*. CRE03743, *C. remanei*. CBN18384, *C. brenneri*.

**Figure S2.**
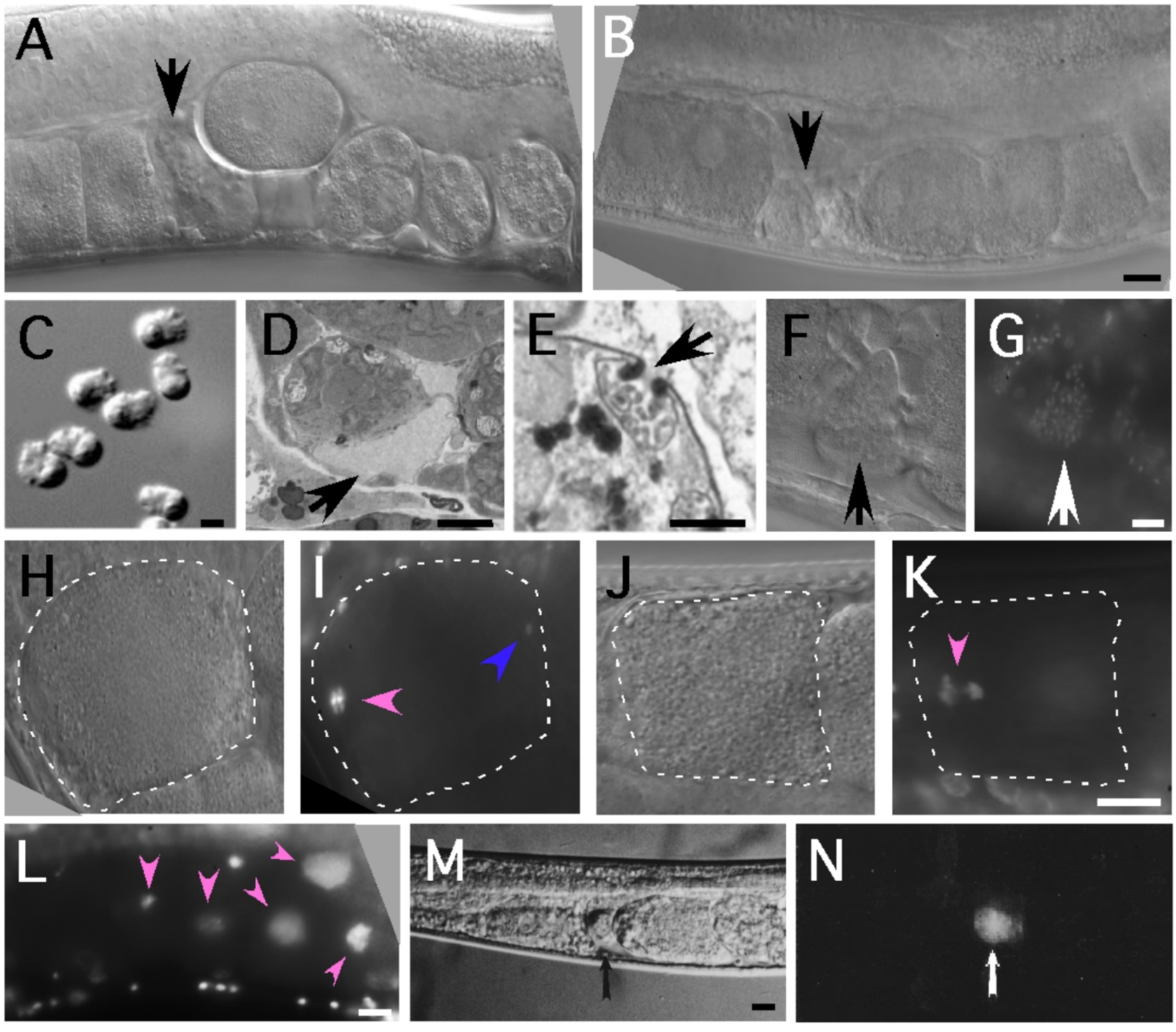
*spe-13(hc137)* fertility phenotypes and sperm morphology. (**A-B**) DIC images of (**A**) a N2 wild-type hermaphrodite and (**B**) a *spe-13(hc137)* hermaphrodite in the region of the spermatheca. For **A** and **B** the arrow indicates *the* position of the spermatheca with the oviduct on the left and the uterus on the right. Note the developing embryos in the uterus of wild-type in contrast the unfertilized eggs in the uterus of the *spe-13* mutant. (**C-E**) The morphology of *spe-13(hc137)* mutant sperm is indistinguishable from wild-type. (**C**) A DIC image of sperm dissected from a *spe-13(hc137)* male and activated in vitro with pronase. (**D**) A Transmission electron micrograph (TM) of a hermaphrodite derived sperm. The arrow points to the pseudopod. (**E**) A TM showing a fused membranous organelle. The arrow points to the fusion pore. (**F-G**) Sperm populate the spermatheca of *spe-13(hc137)* hermaphrodites. A DIC image of the spermatheca (**F**) and a corresponding DAPI-stained image of the same spermatheca (**G**). The bright staining spots are many sperm nuclei. Arrows indicate the position of the spermatheca. (**H-K**) *spe-13(hc137)* mutant sperm are unable to enter eggs. Alternating DIC and DAPI-stained images of the same embryos (**H-I**) or unfertilized *spe-13* eggs (**J-K**) in the distal uterus. (**I**) In wild-type one cell embryos, maternal DNA (pink arrow) and paternal DNA (blue arrow) can be seen. (**K**) Eggs pass into the uterus of *spe-13(hc137)* hermaphrodites without sperm entry. Only maternal DNA (pink arrow) arrested in anaphase I can be seen. (**L**) Unfertilized eggs become endomitotic in the uterus of *spe-13(hc137)* hermaphrodites. (**M-N**) Sperm from *spe-13(hc137)* mutant males can migrate to the spermatheca. Males were soaked in the fluorescent vital dye SYTO-17 and mated with *daf-4(e1364)* hermaphrodites overnight. *daf-4* hermaphrodites were then mounted for fluorescent imaging the following day. (**M**) A DIC image and corresponding fluorescent signal (**N**) of *spe-13(hc137)* male-derived and SYTO-17 labeled sperm can migrate to the spermatheca of the recipient hermaphrodite. Arrows point to the position of the spermatheca where fluorescent label and thus sperm have accumulated. All bars in this figure are 10 µm except (**C**) 5 µm, (**D**) 1 µm, (**E**) 0.5 µm.

**Figure S3.**
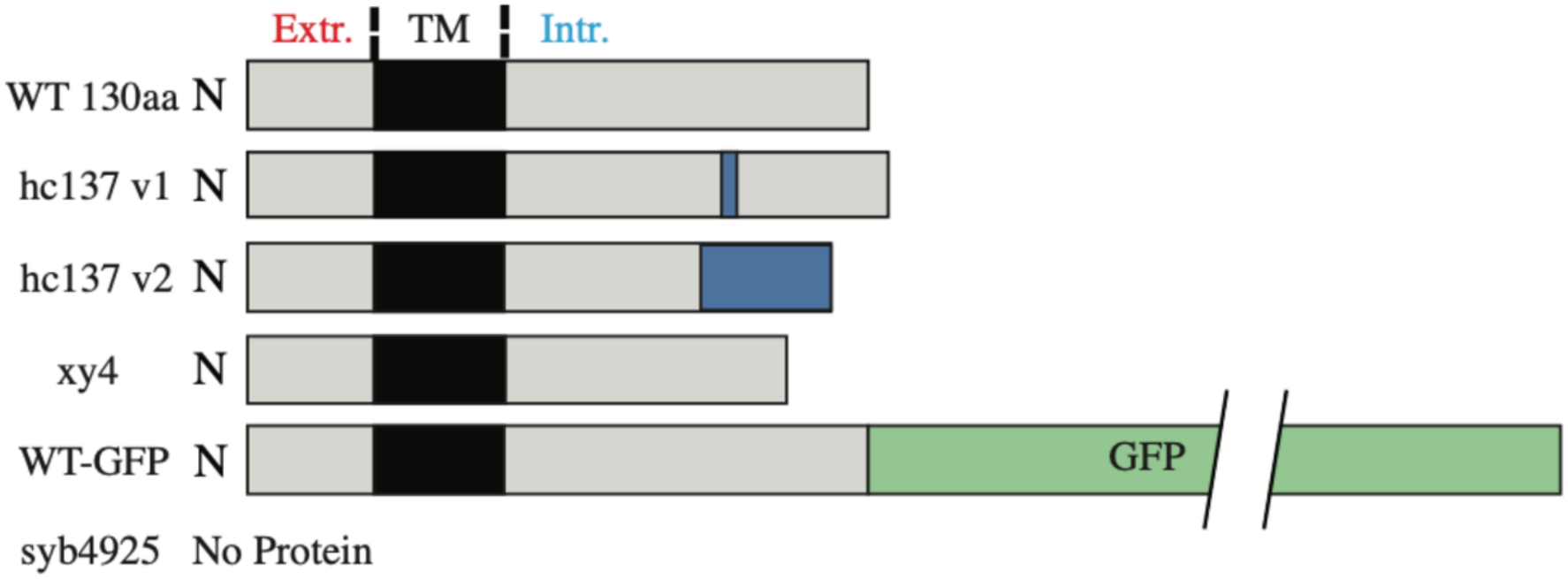
Illustration of predicted protein structure of wild type SPE-13 and *spe-13* mutant alleles. TM, transmembrane. Extr, extracellular. Intr, intrecellular. Gray and black box indicates wild type protein sequence. Blue boxes indicate mutated protein sequences.

**Figure S4.**
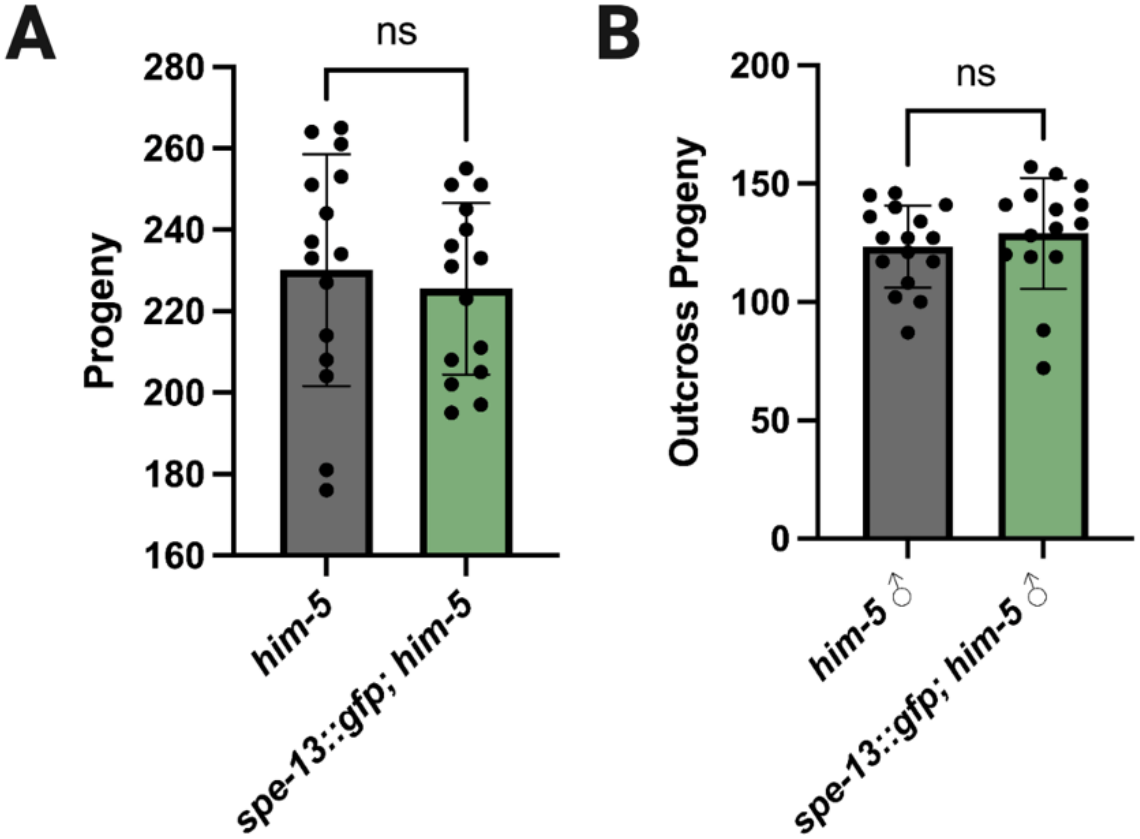
Fertility assays of SPE-13::GFP strain. (**A-B**) The fertility of genome edited hermaphrodites (**A**) and males mated to *dpy-5* hermaphrodites (**B**). (Error bars represent the standard deviation [SD]. n≥10, two-tailed unpaired Student’s t-test, p>0.05.)

